# Opioidergic neurons modulate parental attentiveness in biparental poison frogs

**DOI:** 10.64898/2026.11.30.770081

**Authors:** Billie C. Goolsby, A. Zachary Reddy, EmJ Rennich, Tony G. Chen, Ashlyn A. Callan, Loranzie S. Rogers, Yunming Wu, Prateek Kalakuntla, Melody J. Dailey, Penelope R. Baker, Marc Soong, Lucy G. Anderson, Marie-Therese Fischer, Madison P. Lacey, Katelyn Santa Maria, Mark R. Cutkosky, Lauren A. O’Connell

## Abstract

Biparental care requires coordinated efforts, yet how offspring signals and molecular processes in the parental brain interact to sustain this behavior remains unclear. Using the obligately biparental mimic poison frog (*Ranitomeya imitator*), we identify an offspring specific vibrational signal that, when reproduced with a robotic tadpole, transiently increases parental attendance. Combining molecular profiling and comparative cell mapping, we show that biparental care recruits a conserved preoptic neural cell population coexpressing the opioid precursor proenkephalin and galanin, a marker of mammalian parental neurons. We further show that opioid antagonists reduce paternal attendance in highly coordinated families. Collectively, our results suggest that both endogenous opioids and a specific hypothalamic cell type control (bi)parental care across tetrapods.

## Introduction

Parental care is theorized to evolve in response to high offspring need and is intensified by unpredictable environments (*1*, *2*). While most care falls to a single parent, obligate biparental care—where mothers and fathers must jointly provide care—has independently evolved in almost all vertebrate lineages (*1*, *3–6*). Offspring signals, such as begging for resources (*7*) further shape these parent–parent dynamics (*8*, *9*). Prior work in facultative biparental systems (*10–13*) has revealed how parent-parent conflict due to mating opportunities or care costs can reduce offspring fitness (*13–15*), whereas cooperation between parents can enhance offspring fitness (*16*). However, because facultative systems can often survive on a single parent’s care, the option to defect on care duties complicates efforts to identify the mechanisms underlying parental coordination (*17*). Obligately biparental systems, where neither parent can succeed alone and defection is not an option, offer an opportunity to isolate the circuits that support parental coordination while minimizing sexual conflict confounders (*18*, *19*). Therefore, obligate biparental models offer powerful insight into the physiological mechanisms by which animals negotiate and coordinate to accomplish a shared goal.

Across vertebrates, parental care recruits highly conserved brain regions (*20–28*), including the basal ganglia, bed nucleus of stria terminalis (BST), lateral septum, and the preoptic area (POA). Mammalian studies, largely limited to maternal or facultative biparental care systems, have identified circuits governing pup retrieval and other caregiving decisions, in addition to the physiological processes supporting the transition to parenting (*29*, *30*). At the cellular level, parental care across vertebrates has been linked to POA neurons expressing galanin (*27*, *31*, *32*), a neuropeptide whose signaling interacts with endogenous opioid pathways (*33*, *34*) linked to motivation, reward, and salience (*35*). These signaling systems are also implicated in mammalian parent-offspring bonding (*36–40*) but remain comparatively understudied outside of mammals, despite being more ancestral than other neuropeptides like oxytocin (*41*, *42*). How these regions and neurochemical systems support coordination between parents remains largely unresolved.

Here, we used the obligately biparental and genetically monogamous mimic poison frog *Ranitomeya imitator*(*43–45*) to test the hypothesis that behavioral coordination between parents shapes offspring care. If coordination is a meaningful behavioral property, rather than the sum of two parents acting independently, we predicted that pairs would differ in how closely they coordinate. We next predicted that more coordinated pairs would have higher reproductive success. As *R. imitator* tadpoles beg with a robust vibrational display (*6*, *46*), we asked whether offspring signals influenced coordination or acts on each parent separately. Finally, we hypothesized that coordinated care may be driven by shared neural mechanisms across tetrapods (*27*, *31*, *32*, *47*). Taken together, these findings would suggest that the evolution of biparental cooperation expands from conserved cellular mechanisms underlying parental care.

## Results

### Biparental coordination is a stereotyped behavior

*R. imitator* parents typically coordinate care through a stereotyped sequence of sex-specific tasks (*6*, *43*, *48*), **Fig 1**) that result in tadpoles receiving unfertilized, trophic egg meals. However, uniparental visits, which are less favorable for offspring outcomes (*6*), may also occur. To track coordination and its relationship to offspring investment over time, we monitored *R. imitator* family pairs continuously in their home tanks during a single tadpole-rearing window (n = 26 recordings across 8 breeding pairs, x̃ = 29 days per recording, 2-5 recordings/pair), beginning on the day of tadpole deposition into an available water canister (“nest”). Nest visits were classified as paternal, maternal, or coordinated according to which both parents were simultaneously present (**Fig 1**). Coordinated care begins when fathers sing to mothers as they visit a nest pool. Both parents then enter the pool vent-first as the male continues to call and tadpoles beg vibrationally for food. Parents ‘turn-take’, entering and leaving the nest repeatedly throughout a coordination bout (**Fig 1A, Supplementary Video 1**). At the end of the coordination bout, mothers lay unfertilized, trophic eggs for tadpoles to eat. Distinct from biparental coordination, each parent also individually visits the nest. In uniparental attendance, male calling is absent and females infrequently provision eggs (<3%, **Fig 1A, Fig S1**). Coordinated visits lasted significantly longer than uniparental visits (log-transformed duration fold difference, *p* = 0.0005, r = 0.74, Wilcoxon signed-rank test with matched-pairs rank-biserial correlation; **Fig 1B**). In a subset of recordings (**Methods**), we manually inspected nests in addition to camera recordings after coordinated visits to count trophic eggs. Parental coordination correlated positively with the number of eggs delivered (ρ = 0.73, *p* = 0.002, n = 15, Spearman’s correlation coefficient; **Fig 1C**), consistent with previous reports that coordination may facilitate egg feeding and increase offspring fitness (*6*), leading us to ask whether higher coordination scales with higher care.

**Figure 1.**
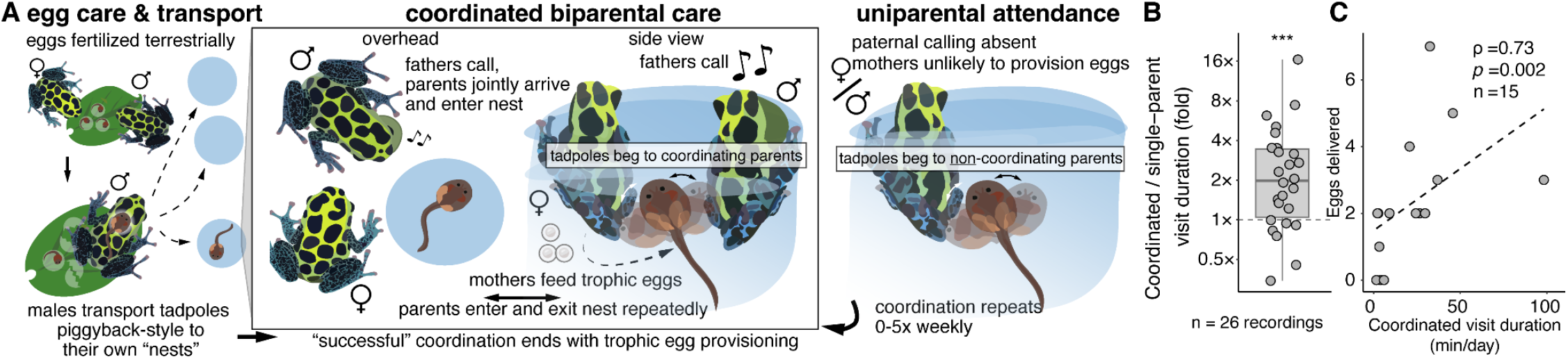
**Parental care in the biparental poison frog *Ranitomeya imitator***. (**A**) Overview of parental behavior in *R.* imitator. Pairs terrestrially lay their eggs, with fathers primarily caregiving. When eggs develop to a larval stage, one parent (typically father) transports tadpole larvae piggyback style into individual bromeliad pools of water (*49*). Fathers then call mothers to these “nests”, where mothers provision a trophic egg for tadpoles to consume (*6*, *43*). In addition to coordinated biparental care, parents also individually attend to the nest, often without feeding or calling. Although tadpoles continue to beg, trophic feeding is infrequent (2/822 solo maternal visits (0.24%) resulted in egg feeding if coordination did not occur within 12 hr, see **Fig S1**). (**B**) Coordinated visits last significantly longer than single parent visits (*p =* 0.0005, V = 305, Wilcoxon signed-rank test with matched-pairs rank-biserial). (**C**) We found a significant correlation between eggs provisioned and parental coordination (minutes/day, p = 0.002, ρ = 0.73, n = 15, Spearman correlation coefficient).

### Biparental coordination is a pair-level trait

We first asked which metrics reflected the dominant structure of parental behavior considering the full repertoire of individual and joint care metrics. When all six per-day metrics (daily visit frequency and daily visit duration) for the father, the mother, and coordinated visits were entered into a single PCA (**Fig 2A**), the first component (PC1) explained 37.7% of the variance, exceeding the null, chance distribution (PC1: *p* = 0.003; PC2: 24.6% of variance, *p* = 0.13, Horn’s parallel analysis, **Fig S2**). Coordinated visit rate and paternal visit rate carried the largest weight in PC1 (loadings: 0.53 and 0.52, respectively).

**Figure 2.**
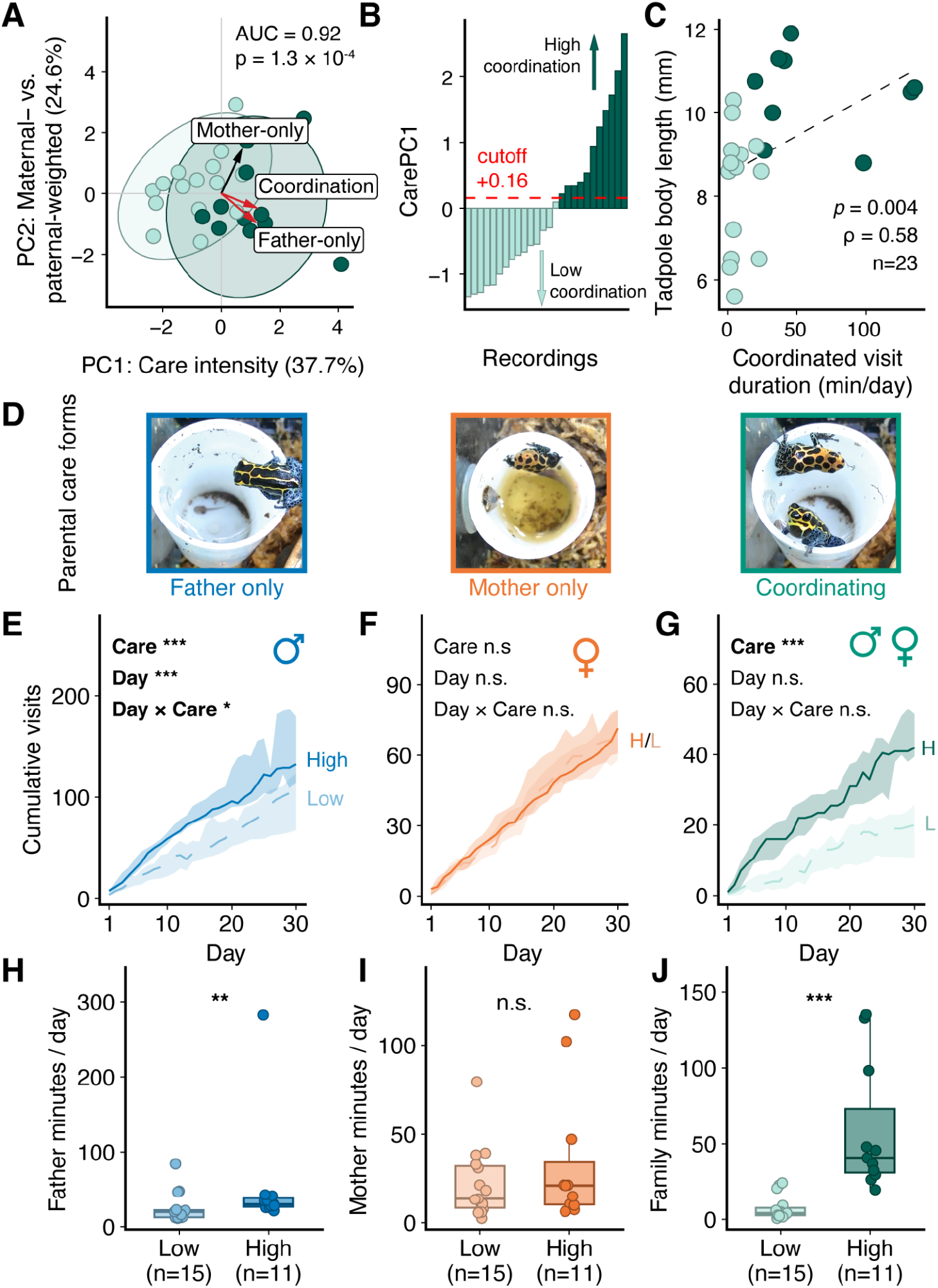
Poison frog families vary in their coordination levels. **(A)** PCA of 6 parental care metrics (daily visit frequency and duration). Points are colored by care classification assigned under the CarePC1 rule (see **Methods**). Shaded regions show 95% confidence. Red, bolded arrows highlight the loadings the analysis emphasizes (coordinated and paternal visit frequency) with maternal visit frequency for reference. **(B)** Composite care index CarePC1 (dark teal = high care, light teal = low care) from coordinated visit frequency and duration(cutoff = +0.16, **Methods**). Classification color (High/Low) in **(A)** derives from the two-variable family-only CarePC1 index, whereas the axes shown come from the six-variable PCA used for visualization. **(C)** Tadpole body length positively correlates with coordinated visit duration (*p* = 0.004, ρ = +0.58, n = 23, Spearman). **(D)** We analyzed uniparental and combined parental behaviors (father-only, blue, mother-only, orange; coordinated, green). High- and Low-care families differed in paternal **(E**, *p =* 6.5×10^-4^) and coordinated **(G**, *p =* 1.2×10⁻^5^) cumulative visits over the observation period, but not mothers **(F**, *p =* 0.37, negative binomial GLMM). Paternal (**H**) and coordinated (**J)** visit length per day were significantly higher in High-care families (*p* = 1.8 × 10^-6^-0.008), while maternal contact length did not differ (**I**, *p* = 0.54). Lines in (**E**–**G**) are the median cumulative visits per care level and shading is the interquartile range (solid, High-care; dashed, Low-care). Significance: 0 < *** < 0.001 < ** < 0.01 < * < 0.05 < n.s. (not significant).

Given that care intensity explained the majority of variance, then we constructed a coordination-only care index (CarePC1, **Methods**). We classified families as High-care (n=11) or Low-care (n=15) by k-means clustering (k=2) on CarePC1 (**Fig 2B**). This classification was robust to different methods of clustering (**Fig S2, Methods**) giving us confidence in our classification strategy. The High-care and Low-care groups (defined by the coordination-only CarePC1) separated cleanly along the prior six-variable axis (AUC = 0.92, *p* < 0.001, Wilcoxon rank sum test; **Fig 2A**), confirming that the biparental-only summary captures the same major mode of variation as the full six-metric description. Indeed, longer joint nest attendance correlated positively with offspring size (ρ = 0.58, *p* = 0.004, n = 23; Spearman correlation coefficient; **Fig 2C**), supporting the hypothesis that coordinated parental investment improves offspring outcomes.

To resolve how individual and combined parental efforts (**Fig 2D**) contributes to the high- vs. low-care family phenotype, we examined visits separately by parent per care group as both cumulative visits over the first 30 recording days (**Fig 2E-G**) and as nest attendance duration per day (**Fig 2H-J**).Fathers in High-care pairs visited around 1.6× as often as fathers in Low-care pairs (*p* = 7×10^-4^), but visit rate declined across the window (day β = −0.019, *p* = 7 × 10^-7^), and the gap between groups narrowed with time (day × care β = −0.016, *p* = 0.03; **Fig 2E**). High-care fathers also spent more minutes per day at the nest (Wilcoxon rank-sum test, *p* = 0.008, d = 0.57; **Fig 2H**). Maternal effort did not differ between groups: attendance rates were not statistically different (*p* = 0.37-0.40; **Fig 2F**), nor minutes per day (*p* = 0.51, d = 0.41; **Fig 2K**). High-care pairs made around 2.5× as many coordinated visits per day (*p* = 1 × 10^-5^) with no significant change related to time (*p* = 0.23-0.76; **Fig 2G**), and coordinated visits lasted longer per day (*p* = 2×10^-6^, d = 1.82; **Fig 2M**). Together, these results suggest that High-care fathers invested intensively during the earlier phases of tadpole development and relaxed as the tadpole matured, whereas biparental coordination behaved as a stable, pair-level phenotype.

### A robotic begging stimulus drives transient parental responses without shifting pair-level coordination

*R. imitator* tadpoles beg to both parents for food with a vibrational motor display before and during parental coordination (*6*, *46*). Begging is theorized to be a direct solicitation of egg meals from mothers (*46*, *50*), but it is unknown whether begging produces a behavioral response in males. We thus asked whether offspring signaling influences individual or coordinated care. However, tadpoles do not readily beg on command, precluding direct manipulation. As *R. imitator* parents prioritize location over direct kin recognition (*51*), we updated a robotic tadpole mimic (TadBot, (*52*), **Methods**) to deliver controlled, repeatable mechanical begging stimuli during parent visits (**Fig 3A**). Because the frequency of tadpoles’ vibrational displays was unknown, we recorded triaxial acceleration from live *R. imitator* tadpoles (n=11) during begging (n=136 events) and spontaneous wiggling (n=74 events), and from TadBot (n=26 actuations; **Fig 3B**). Begging concentrated between 13 and 17 Hz (dominant-axis peak frequency, per-tadpole mean ± SD 14.4 ± 3.0 Hz), whereas wiggling was more broadly distributed, with a substantial component below 10 Hz. Within tadpoles, begging peaked at a higher frequency than wiggling (paired t-test, t_10_ = 2.82, *p* = 0.018, n = 11; **Fig 3C**). TadBot’s peak frequency (13.5 ± 1.1 Hz, n = 14 recordings) was indistinguishable from natural begging (Mann–Whitney U = 105, p = 0.12; **Fig 3C**).

**Figure 3.**
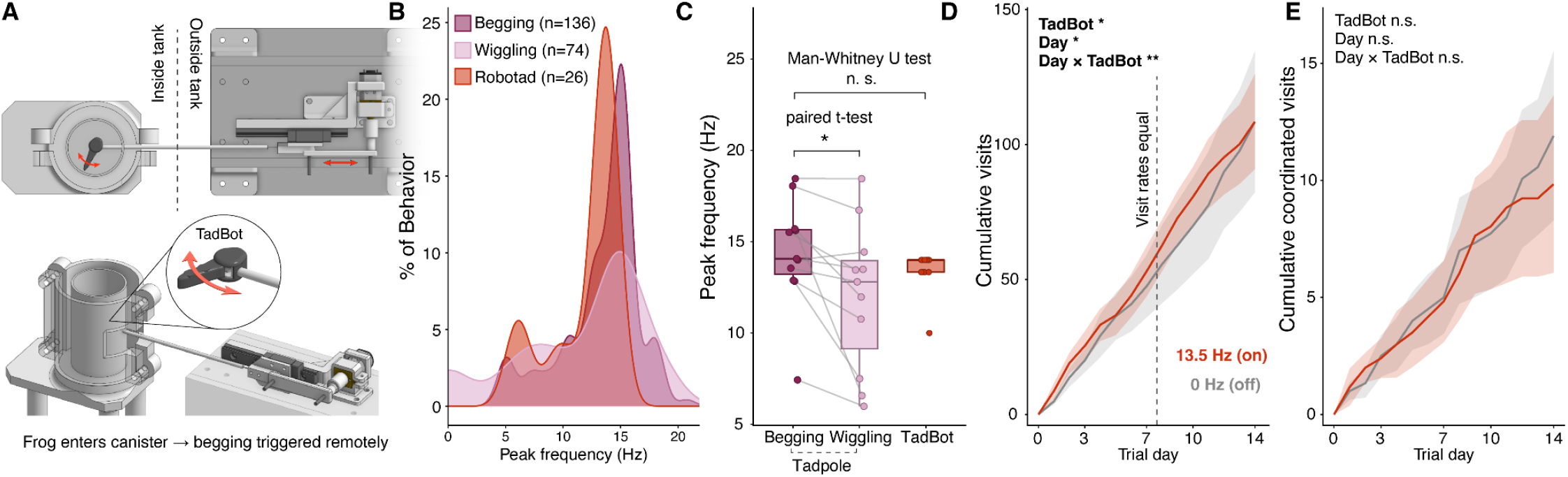
TadBot is a remotely controlled robotic tadpole that influences parental visitation but does not flip the underlying coordination phenotype. **(A)** Schematic and photographs of TadBot, a 3D-printed canister insert in which a silicone-encased, paddle-tipped actuator (driven by an external linear actuator outside the tank) generates frequency-controlled vibrations to mimic *R. imitator* tadpole begging. TadBot was activated remotely once a parental visit had been confirmed. **(B)** Density distributions of dominant peak accelerometer frequency (Hz) for natural Begging (n = 136 events), spontaneous wiggling (n = 74), and TadBot vibration (n = 26), recorded from 11 *R. imitator* tadpoles. Begging and TadBot peaks both fall between 13–17 Hz; wiggling is lower frequency. **(C)** Per-individual mean peak frequency for begging, wiggling, and TadBot. Begging frequency was significantly higher than Wiggling (paired t1₁₀ = 2.82, *p* = 0.018, n = 11 tadpoles). TadBot frequency (mean 13.5 Hz) was statistically indistinguishable from natural Begging (Mann–Whitney U = 105, *p* = 0.12), validating TadBot as a frequency-matched mimic of begging. (**D**) Cumulative parental visits over the 14 trial days presented within-tank with a non-vibrating TadBot (0 Hz, grey) or a TadBot vibrating at the begging frequency (15 Hz, red). Lines are the mean, accumulating visits per tank; shading is ± 1 SE across tanks (jackknife resampling). Parents made 1.5 times as many visits on the first trial day when TadBot vibrated (*p* = 0.017), visits rose by 3.4% per day with TadBot off (*p* = 0.027), and the day × TadBot interaction was significant (*p* = 0.007). The dashed line marks the trial day on which the modelled visit rates of the two conditions are equal (day 8). **(E)** For coordinated visits, neither TadBot (*p* = 0.39), day (*p* = 0.46) nor their interaction (*p* = 0.075) was significant. The two-frequency-choice experiment is shown in **Fig S3G–H**. Significance: 0 < *** < 0.001 < ** < 0.01 < * < 0.05 < ns. “ns” = not significant. Box plots show median and IQR; individual observations are plotted and paired observations are connected by lines.

To test whether sustained begging shifts an established coordination phenotype, we compared a TadBot vibrating at the begging frequency (13.5 Hz) with a non-vibrating control (0 Hz) within tanks (n = 6 pairs). Over the first three trial days, the 13.5 Hz TadBot increased total parental visits per day relative to the 0 Hz control (paired t_5_ = 3.15, *p* = 0.025; **Fig 3D**). When modeling over the 14 trial days, parents made approximately 1.5× as many visits when TadBot vibrated (*p* = 0.017), but this difference shrank as the trial went on (day × TadBot, *p* = 0.007), with visit rates equal by trial day 8. Coordinated visits did not differ between conditions in the same model (TadBot *p* = 0.39; day × TadBot *p* = 0.075; **Fig 3E**). Neither paternal (t_5_ = 1.08, p = 0.33), maternal (t_5_ = 0.86, p = 0.43), nor coordinated visit rate (t_5_ = 0.00, p = 1.0) changed on its own, and family-only CarePC1 did not shift between conditions (t_5_ = −0.19, *p* = 0.86; mean ΔCarePC1 = −0.08; **Fig S3E**). In a separate cohort where we compared parental response to TadBot with that of a living tadpole (n = 6 pairs), CarePC1 did not differ significantly (t_5_ = −1.17, *p* = 0.29), nor did individual or coordinated parental visits per day (t_5_ =-1.75–0.40, *p* = 0.14–0.80, **Fig S3A–D**). When parents were given a choice between two TadBots vibrating at 13.5 and 20 Hz, parents showed no preference in visits/hr (paired t_3_ = −0.76, p = 0.50) and only a non-significant trend toward more time at the 20 Hz TadBot (t_3_ = 2.39, p = 0.097; **Fig S3G–H**). Collectively, begging raised parental attendance without changing a pair’s coordination level, implying that offspring demand and parental coordination are dissociable. In other words, synchronized visits are not likely to be set by offspring need alone.

### Begging engages preoptic opioidergic neurons selectively in coordinated families

*R. imitator* tadpoles beg to conspecific adults of either sex. Begging is theorized to be a solicitation of egg meals from mothers (*46*, *50*), but its function is unclear for fathers. Given that simulated begging did not influence biparental coordination (**Fig 3**), but individual parental effort, we next asked what neural pathways begging may recruit. We chose to molecularly profile the brains of parents during begging and nonbegging interactions with tadpoles. We exposed five fathers and five mothers per stimulus to a begging or neutral offspring stimulus, and collected brains for phosphoTRAP (*53*), isolating the actively translating mRNA pool from neurons engaged during the trial (**Fig 4A**). We cryodissected three forebrain regions: the pallium (including the amphibian homolog of the hippocampus (*54*, *55*)), subpallium (including the basal ganglia (*56*)), and preoptic area of the hypothalamus with surrounding hypothalamic structures (POA), which are thought to play a role in parental behavior in poison frogs and vertebrates generally (*27*, *28*, *57*). We asked which transcripts were enriched during begging versus neutral exposure to distinguish begging-sensitive neurons from solely offspring-sensitive neurons (**Fig 4A, C-D**). Mates showed greater-than-chance correlation of baseline POA transcriptomes compared to every other potential male-female pairing (label-permutation *p* = 0.025, n = 9 pairs; **Fig 4D**), potentially evidence of transcriptional synchrony between partners (*58*). The POA carried the largest translational response of the three regions. In the POA, 19.8% of detected transcripts were differentially translated (DT; IP vs input, *p*_adj_ < 0.05) in at least one condition (289 in begging only, 1,093 in no-begging only, and 141 in both, of 7673), compared with 2.6% in the pallium and 6.4% in the subpallium (**Fig 4C, Fig S4**). The begging-specific fraction was also highest in the POA (3.8%, vs 0.8% in the pallium and 3.0% in the subpallium, **Fig S4**).

**Figure 4.**
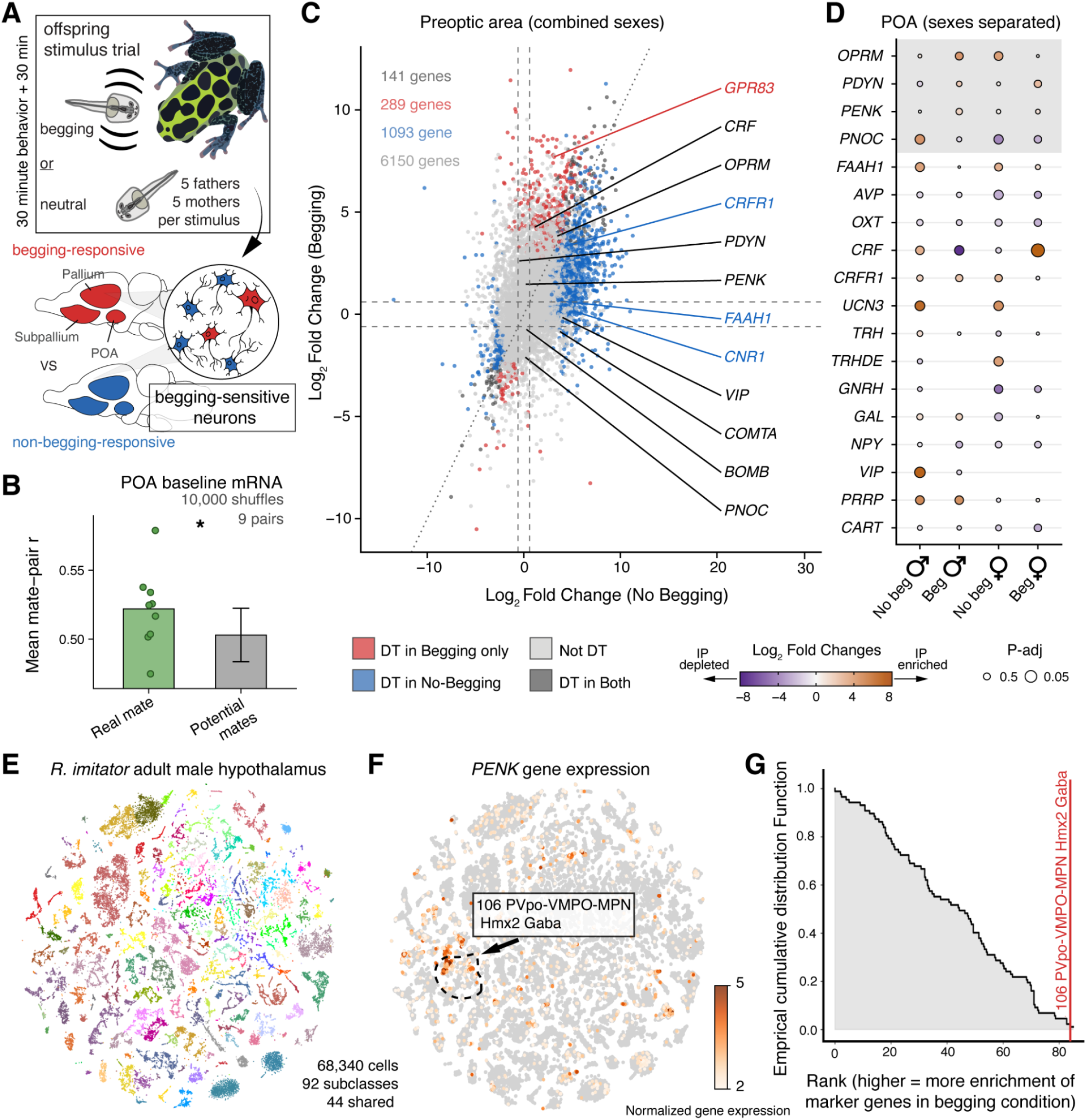
Offspring begging engages opioid transcripts marking a conserved preoptic cell type. **(A)** phosphoTRAP experimental design. In a 30-minute offspring-stimulus trial, a tadpole either solicited care (begging) or was present in a neutral state (no begging). Five fathers and five mothers were tested per stimulus, and brains were collected 30 minutes later to isolate the actively translating mRNA pool. Begging-responsive (red) and non-begging-responsive (blue) neurons were profiled across pallium, subpallium, and preoptic area (POA). **(B)** Baseline transcriptional synchrony in the POA between mates. The mean Pearson *r* across real mate pairs (green bar, n = 9; green dots are individual mate pairs) exceeded the null expected for potential mates, generated by 10,000 label permutations of male identity (grey bar; error bar, ± 1.96 SD; label-permutation test, *p* = 0.025). **(C)** POA volcano plot (combined sexes). Each point is a gene; axes show log₂fold change (IP vs input) under the no-begging (x) and begging (y) conditions. Genes are classed as differentially translated (DT) in begging only (red, n = 289), in no-begging only (blue, n = 1093), in both (dark grey, n = 141), or in neither (light grey, n = 6150). Selected transcripts are labeled. **(D)** Curated panel of 19 neurochemical POA transcripts across sex × stimulus combinations (♂ no beg, ♂ beg, ♀ no beg, ♀ beg). Dot color is log_2_fold enrichment in IP (orange) or depletion (purple), size scales inversely with p_adj._ The shaded band marks the opioid system (*OPRM*, *PDYN*, *PENKA*, *PNOC*), preferentially IP-enriched in parents during begging. **(E)** t-SNE embedding of 68,340 cells from *R. imitator* adult male hypothalamus, colored by subclass (92 subclasses total; 44 shared with mouse). **(F)** Same embedding as in **(E)**, colored by normalized *Penk* (proenkephalin) normalized gene expression. Dashed outline marks subclass 106 (extended name 106 PVpo-VMPO-MPN Hmx2 Gaba from (*70*)). **(G)** Empirical cumulative distribution of subclass ranks by marker-gene enrichment in the begging condition (higher rank = greater enrichment). The red line marks subclass 106.

As the POA signature was both the largest and the most enriched for socially relevant peptides, we examined sex-specific patterns in a curated panel of 19 opioid, endocannabinoid, and neuropeptide transcripts (**Fig 4D**), owing to their conserved role in parenting, parent-offspring attachment, mating (due to egg-laying), and reward (*37*, *39*, *59–61*). As most of these changes did not survive multiple-testing correction, likely due to low sample size, we interpret them as a consistent begging-biased trend in the POA rather than a demonstrated enrichment. The strongest begging-specific transcript was the G protein-coupled receptor *Gpr83* (*p_adj_* < 0.0001), which is associated with the perception of pleasurable touch (*62*) and governing of energy homeostasis (*63*). Endocannabinoid genes fatty acid amide hydrolase 1 (*Faah1*, the catabolic enzyme required to break down ananadamide, an endogenous molecule functionally similar to THC) and cannabinoid receptor 1 (*Cnr1)*, were significantly enriched in the non-begging group, which may suggest begging may decrease translation of ligands breaking down reward molecules. Likewise, the parental-aggression-associated neuropeptide urocortin-3 (*Ucn3*, (*64*)) was differentially translated only in the no-begging condition and almost undetected in the begging condition. The opioid ligands prodynorphin (*Pdyn*) and proenkephalin (*Penk*), which, like mice, are cleaved to dynorphin and enkephalin in frogs (*41*, *65*), and the mu-opioid receptor *Oprm1* showed begging-biased enrichment in fathers (LFC +2.2, +1.8, and +5.0, respectively) and mothers (+3.0, +1.1, and +0.2) with begging-biased depletion of prepronociceptin (*Pnoc*), which encodes the nociceptin ligand involved in the sensation of pain and appetite (*66*). We additionally found sex-specific patterning in the corticotropin response, which is known to have both activational and inhibitory roles in parental care (*67*, *68*). Corticotropin-releasing factor (*Crf*) was strongly enriched in begging-exposed mothers (LFC +9.3, *p_adj_* = 0.020) and depleted in begging-exposed fathers (−8.0, *p_adj_* = 0.19). Similarly, corticotropin-releasing factor receptor 1 (*Crfr1*) was depleted in begging-exposed mothers and modestly enriched in fathers, inverse to the action of *Crf*. Together, these data suggest that the POA response to offspring is also potentially sexually dimorphic rather than a single begging module.

We next asked what opioidergic neuronal populations in the hypothalamus may regulate parental behavior. We leveraged a *R. imitator* snRNAseq atlas mapped to the *M. musculus* single cell atlas (**Fig 4E**, (*47*)) and performed SAMap, which searches for cell type homology between extant species (*69*). For homology mapping, we used the *Mus musculus* brain scRNAseq atlas (*70*) using the subclass clustering resolution (92 subclasses identified in *R. imitator*). Our mapping strategy revealed that, among the 73 subclasses in the mouse hypothalamus and extended amygdala (HY-EA) cell type taxonomy, 44 were homologous with *R. imitator* (**Fig S5**). We explored whether any of the opioid genes identified as enriched in our phosphoTRAP experiment were highly expressed in a specific subclass, which would indicate a potential neuronal population involved in parental care. We found that *Penk*, which showed begging-biased enrichment in both sexes, was highly expressed in a mouse-homologous subclass 106 (extended name: subclass 106 PVpo-VMPO-MPN Hmx2 Gaba, **Fig 4F-G**). Strikingly, this was also one of the two hypothalamic subclasses in *R. imitator* to express galanin (*Gal*), a neuropeptide marking neurons that govern parenting in mice (*32*). We then tested whether marker genes for each hypothalamic cell type were enriched in the phosphoTRAP immunoprecipitate specifically in the begging condition. Out of 92 tested cell types, markers for cell type 106 were the 3rd most enriched, only slightly behind subclass 77 (extended name: 077 CEA-BST Gal Avp Gaba) which is the other mouse-homologous *Gal*^+^ population in poison frogs (**Fig 4G, Fig S5**). This suggested that a cell type conserved across tetrapods (**Fig S5**, (*47*)) may be stimulated by tadpole begging and potentially have a conserved function.

### Coordination of care in poison frogs uses a conserved preoptic opioidergic subclass and naltrexone disrupts paternal care

Given these findings, we next asked whether *Penk*- and *Gal*-expressing neurons were preferentially activated in coordinating frogs using multiplexed fluorescence *in situ* hybridization (RNAscope) to simultaneously detect *Penk*, *Gal*, and *Fos* across multiple brain regions. We compared parents sampled while actively coordinating care with their mate to non-coordinating parental controls (**Fig 5A**; n = 33 animals) and quantified, per region, *Fos*^+^ cell density and the fraction of *Fos^+^* cells among *Penk*⁺, *Gal*⁺, and *Penk*⁺/*Gal*⁺ cells (**Methods**). Among *Penk*^+^/*Gal*^+^ double-positive cells, coordinating frogs showed a higher triple-positive fraction in the anterior preoptic area (APOA; Mann–Whitney test, *p* = 0.0007, Benjamini–Hochberg q = 0.004, n = 12 vs 10) and in the ventral hypothalamus (VH; *p* = 0.012, q = 0.035, n = 14 vs 10; **Fig 5B**), consistent with recruitment of this opioidergic and galaninergic preoptic population during active coordination.

**Figure 5.**
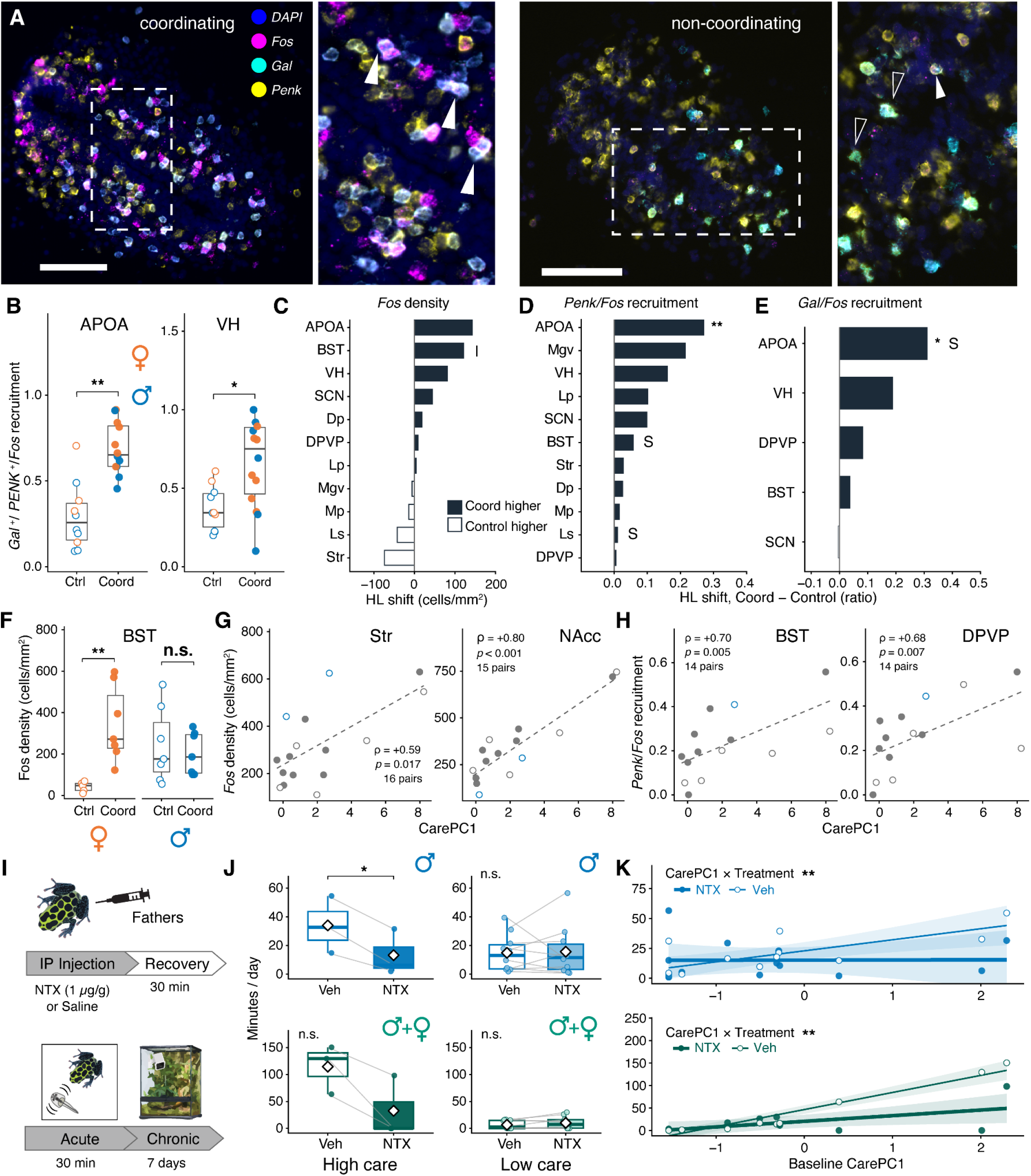
Coordinated parental care recruits a conserved *Penk^+^/Gal^+^* preoptic population, and opioid blockade reduces paternal care in highly coordinated families. **(A)** RNAscope FISH in hypothalamic sections from a coordinating (left) and a non-coordinating (right) parent: DAPI (blue), *Fos* (magenta), *Gal* (cyan), *Penk* (yellow). Insets show the boxed region at higher magnification; filled white arrowheads mark triple-positive (*Penk*⁺/*Gal*^+^/*Fos*^+^) cells, open arrowheads mark double-positive (*Penk*^+^/*Gal*^+^) cells. Scale bar, 100 µm. **(B)** *Gal*^+^/*Penk*^+^ double-positive *Fos* recruitment (i.e., triple-positive recruitment) in APOA and VH. Points are individual animals (n=9 coordinating mothers, 6 control mothers, 10 coordinating fathers, 8 control fathers), colored by sex (blue, male; orange, female); filled = coordinating, open = control (non-coordinating parent).. In (**C–E)**, bar length is the Hodges–Lehmann estimate of the coordinating − control location effect size; significance calculated by two-sided Mann–Whitney U test. Filled bars, higher in coordination; hollow bars, lower in coordination. Black significance values are after Benjamini-Hochberg correction. S marks a main effect of sex and I a sex × condition interaction (two-way ANOVA, *p* < 0.05). **(C)** Regional screen of *Fos*^+^ cell density (cells/mm^2^). **(D)** Regional screen of *Penk*^+^ *Fos* recruitment (fraction of *Penk*^+^/*Fos*^+^ cells). **(E)** Regional screen of *Galanin*⁺ *Fos* recruitment (fraction of *Gal*^+^/*Fos*^+^ cells), restricted to the five regions where *Gal* was quantified. (F) *Fos*^+^ cell density in BST split by sex. The sex × condition interaction seen in **(C)** is driven by females. **(G)** Spearman correlations between CarePC1 and *Fos*^+^ cell density in striatum (Str: ρ = 0.59, *p* = 0.017, 16 pairs) and nucleus accumbens (NAcc: ρ = 0.80, *p* < 0.001, 15 pairs). **(H)** Spearman correlations between CarePC1 and *Penk*^+^ *Fos* recruitment in BST (ρ = 0.70, *p* = 0.005, 14 pairs) and DPVP (ρ = 0.68, *p* = 0.007, 14 pairs). In **(G–H)**, each point is one breeding pair with mates averaged. Grey points are genuine male–female pairs, colored points are single-sex or incomplete measurements; filled = coordinating, open = control (non-coordinating parents). Significance: 0 < *** < 0.001 < ** < 0.01 < * < 0.05 < n.s, or not significant. **(I)** A second cohort of fathers received an intraperitoneal injection of naltrexone (1 µg/g) or saline; after a 30-min recovery, care was scored in a 30-min behavioral trial, and across the following 7 days. Animals received both treatments in a randomized order across two weeks. **(J)** Top row: Fathers-only canister time (min/day), vehicle (Veh) vs naltrexone (NTX), in High-care (left) and Low-care (right) tanks (blue). Naltrexone reduced father care in High-care tanks (paired t₂ = −5.10, p = 0.036, *) but not in Low-care tanks (t₉ = +0.18, p = 0.86, n.s.). Bottom row: Coordinating (joint mother–father) canister time (min/day), Veh vs NTX, High-care (left) and Low-care (right) tanks (green). Naltrexone produced a near-fourfold reduction in High-care tanks (paired t₂ = −3.40, p = 0.077, n.s.) but had no effect in Low-care tanks (6.7 → 10.3; t₉ = +1.59, p = 0.15, n.s.). (**K)** Top: Paternal care vs baseline (saline) CarePC1, revealing that naltrexone flattens the care–CarePC1 relationship. Naltrexone (filled) vs saline (open) fathers; linear mixed model Treatment × Care interaction *p* = 0.004. Dotted line marks the High/Low CarePC1 threshold.[C1] Bottom: Coordinating care vs baseline CarePC1; naltrexone (filled) vs saline (open); Treatment × Care interaction *p* = 0.001. Boxplots show median, interquartile range, and whiskers; white diamonds mark the mean; grey lines connect paired tanks. Significance: 0 < *** < 0.001 < ** < 0.01 < * < 0.05 < ns. “ns” = not significant. Abbreviations: APOA, anterior preoptic area; BST, bed nucleus stria terminalis; VH, ventral hypothalamus; SCN, suprachiasmatic nucleus; Dp, dorsal pallium; DPVP, dorsal/ventral pallidum; Lp, lateral pallium; Mgv, ventral magnocellular nucleus; Mp, medial pallium; Ls, lateral septum; Str, striatum; Nacc, nucleus accumbens.

We additionally screened all quantified regions for coordination-related changes in *Fos*^+^ density and in *Fos* recruitment of *Penk*^+^ and *Gal*^+^ cells (**Fig 5C-E**; full statistics in **Supplementary Table 1**). *Penk*^+^ recruitment was highest in the APOA (Hodges–Lehmann shift +0.27; *p* = 0.0004, q = 0.005), the only region to survive correction, with uncorrected increases in the VH (*p* = 0.015) and lateral pallium (*p* = 0.018) and a trend in the ventral magnocellular nucleus (p = 0.06; **Fig 5D**). *Gal*⁺ recruitment likewise peaked in the APOA (+0.31; *p* = 0.002, q = 0.016), with an uncorrected increase in the VH (*p* = 0.04; **Fig 5E**). For both ratio metrics the APOA also showed a sex main effect (females higher overall; *p* = 0.0497 and *p* = 0.009) without a significant interaction, indicating that both sexes recruit these cells during coordination. Overall *Fos*^+^ density changed less: no region survived correction, and the largest shift, in the bed nucleus of the stria terminalis (BST; *p* = 0.025, q = 0.35; **Fig 5C**), carried the only significant sex × condition interaction in the screen (two-way ANOVA, *p* = 0.007). This interaction was driven by females, whose BST *Fos*^+^ density was eight-fold higher when coordinating (*p* = 0.006), whereas males did not differ (*p* = 1.0; **Fig 5F**), suggesting sex-specific recruitment of the BST during coordination.

We then asked whether individual variation in coordination predicted neural activity. Averaging mates within a breeding pair, CarePC1 correlated positively with Fos+ density in the striatum (Spearman ρ = 0.56-0.59, p = 0.017, n = 18 pairs) and nucleus accumbens (ρ = 0.75, p < 0.001, 16 pairs) and nucleus accumbens (ρ = 0.59, *p <* 0.001, n = 15; **Fig 5G**), and with *Penk*/*Fos* recruitment in the BST (ρ = 0.70, *p* = 0.005, n = 14) and dorsal/ventral pallidum (ρ = 0.68, *p* = 0.007, n = 14; **Fig 5H**); these correlations are uncorrected for the number of regions screened. Together, these results indicate that biparental coordination in *R. imitator* engages a conserved preoptic subclass co-expressing *Penk* and *Gal*, that females additionally recruit the BST, and that a pair’s level of coordination is reflected in the activity of striatal and pallidal regions implicated in reward and motivation.

We next asked whether endogenous opioid signaling is required for paternal care. Fathers received the broad-spectrum opioid antagonist naltrexone (NTX, 1 µg/g, IP) or saline 30 min before returning to the home tank, and father-only and coordinated (joint mother–father) canister minutes per day were tracked over the following seven days, with a within-tank crossover to the alternate treatment (n = 13 tanks; **Fig 5I**). Tanks were stratified as High- (n = 3) or Low-care (n = 10) by applying the family-only CarePC1 rule to the saline period. The effect of NTX depended on care phenotype. In High-care tanks, naltrexone reduced paternal care (paired t_2_ = −5.10, *p* = 0.036) and coordinated care albeit insignificantly (t_2_ = −3.40, *p* = 0.077; **Fig 5J**). In Low-care tanks, neither father-only (t_9_ = 0.18, *p* = 0.86) nor coordinated care (t_9_ = 1.59, *p* = 0.15) changed, plausibly because care in these tanks was already near floor (**Fig 5J**). To confirm that dichotomizing care did not drive this result, we modelled care against the continuous CarePC1 index (**Fig 5K**). Naltrexone flattened the relationship between a tank’s baseline CarePC1 and its realized care for fathers (saline slope +9.3 vs NTX +0.1 min/day per CarePC1 unit (CarePC1 × treatment, t_11_= −3.68, *p* = 0.004, linear mixed model) and for coordinated care (t_11_ = −4.33, *p* = 0.001), indicating that opioid blockade removes the care advantage of the most coordinated families.

## Discussion

Biparental care requires teamwork, but the mechanisms that let two brains act as a coordinated unit have only recently been explored in neuroscience outside of humans (*18*, *58*, *71–73*). Coordination and turn-taking within biparental families is well known (*16*, *74*), but often through the lens of coparents negotiating to resolve care conflicts (*15*, *19*). Obligate biparental systems, however, fit awkwardly within such a model, as cooperation is less costly for coparents than negotiation or defection. We found that in *R. imitator*, mothers in High-care or Low-care families do not differ in their care strategies, suggesting that compensatory care does not occur in this species. Thus, we suggest that coordination in *R. imitator* is a synergistic property of the pair (*74*), similar to other species where coordinating efficiently can be critical for and/or improve reproductive success (*16*, *18*, *77*, *78*). Coordination being synergistic with sex-specific tasks aligns with a general model posed (*6*, *45*, *79*) that coordination offers fitness advantages compared to negotiation or defect, especially in genetically monogamous species.

How offspring cues influence biparental care is a longstanding question (*80*). Tactile contact between tadpole and parent has been long theorized to be the catalyst for anuran parental care, touch (or its absence) was sufficient to induce and inhibit care in at least two species of parental frogs (*81–83*). We emulated the tadpole begging frequency to ask whether this was sufficient to emulate coordination or uniparental care. While we found individual parental attendance increased, biparental coordination was unaffected. At least two potential explanations are possible. Similar to our own results, Ogawa et al. found that coparents did not change provisioning rates in response to changes in begging, but still nonetheless appear sensitive to offspring signals (*80*). This would suggest that, in some species, biparental care may primarily rely on coordinated parenting to achieve a parental care optimum rather than relying solely on offspring signals, which are likely directed towards their own, costlier optimum (*84*). Another possibility is that some component of tadpole behavior critical for coordination could not yet be emulated by TadBot. Begging tadpoles can bite parents’ vents during solicitation, which may be a necessary stimulus for mothers to provision eggs. Additionally, our daily refreshing of olfactory input—an important cue for poison frog decision-making (*85*)—may have been insufficient to convince parents of a living tadpole, which may have responded to some other component of TadBot. The ability for frogs to learn is well supported (*86*), and our findings that parents eventually decrease care of TadBot over a 10-day trial period supports some ability that parents realize the imposter. Future research should iterate upon TadBot to be able to perform these transient behaviors to parse the most meaningful signals required for coordination. Similarly, TadBot can be used to provide asymmetric signals to fathers versus mothers, enabling a reductionistic approach to identify whether different components of begging (frequency, size) matter more depending on the parent, and if parents communicate information about tadpoles from the signals parents receive.

Although tadpole begging is insufficient to induce biparental coordination, it is sufficient to increase individual care efforts. This suggests that begging—and offspring signaling generally—may also serve as a reinforcement mechanism between offspring and parents. This aligns with the notion that parenting, to some extent, must also utilize some reward pathways (*87*). While oxytocin and prolactin are arguably better studied in their facilitation of parental behavior (*88–90*), their role has been primarily studied in the context of specific parental decisions, such as pup retrieval or nursing. However, parenting is not limited to just these behaviors. In the context of altricial parenting, sustained attendance is critical for survival, making parental motivation over offspring development highly important. Endogenous opioids may facilitate the reinforcing aspects of offspring interactions. Our evidence supports this, as endogenous opioid enrichment coincided with experiencing offspring begging, and parental attentiveness was inhibited with a global opioid receptor antagonist. In rodents, endogenous opioids have long been implicated in parental care: they regulate the release of prolactin, which promotes maternal behavior (*91*), and opioid-receptor blockades delay the onset of care (*92*). Thus, we believe endogenous opioids are involved in the salience of offspring signals. Supporting this hypothesis, studies found that allelic variation of endogenous opioid receptors (*Oprm1*) in humans correlates with maternal sensitivity to offspring in humans and nonhuman primates (*61*, *93*). Knockouts of *OPRM1* also appear to inhibit parent-offspring attachment seemingly from the perspective of offspring (*37*).

We identified a conserved opioidergic cell type expressing galanin, a neuropeptide associated with parenting from fish to mammals (*27*, *31*, *32*). Galanin and endogenous opioid peptides and/or their receptors are coexpressed in at least one hypothalamic cell type in three or more vertebrate classes, and subclass 106—the focus of this paper—has a *Penk*^+^/*Gal*^+^ homolog in every vertebrate class except teleosts (*47*). An independent classification of the mouse preoptic area likewise recovered inhibitory galaninergic cell types expressing *Penk* or the opioid gene *Pnoc* (*94*). Yet, *Penk*^+^ cells were not activated by pups in virgin female mice (*32*), and a subpopulation of tuberoinfundibular neurons switches from synthesizing dopamine to enkephalin only under prolactin signaling during lactation (*95*), suggesting that opioid signaling in these cells may be gated by reproductive state rather than constitutive. Our results fit this view: in our biparental species, opioid blockade selectively disrupted coordinated and paternal care rather than care *per se*, and this cell type appears to govern coordination in both parents. The extent of that coordination, however, is likely shaped by activity beyond the hypothalamus. Endogenous opioids in the striatum and nucleus accumbens are well established to support pair bonding in voles (*96*, *97*), and pair bonding shapes interbrain transcriptomic synchrony in that species (*58*), consistent with the preoptic transcriptomic synchrony we observe between mates. Whether this synchrony arises from shared opioidergic state, shared sensory experience of offspring begging, or both, is a natural next question that cell-type-specific manipulation of *Penk*^+^/*Gal*^+^ neurons in each parent could now address.

## Methods

All animal procedures described in this section are approved by the Institutional Animal Care and Use Committee at Stanford University (protocols #34242, #33097).

### Animal husbandry

All *Ranitomeya imitator* adults used in the laboratory study were captive bred in our poison frog colony or purchased from Ruffing’s Ranitomeya (Tiffon, Ohio, USA). One adult male and one adult female were housed together in a 45.72 x 30.48 x 30.48 cm terraria (Exoterra, Rolf C. Hagen USA, Mansfield, MA) containing sphagnum moss substrate, driftwood, live *Pothos* plants, horizontally mounted film canisters as egg deposition sites, and film canisters filled with water (treated with reverse osmosis R/O Rx, Josh’s Frogs, Owosso, MI) for tadpole deposition. Terraria were automatically misted ten times daily for 20 seconds each, and frogs were fed live *Drosophila melanogaster* flies dusted with a vitamin powder and springtails three times per week. The observation housing was set on a 12:12 light cycle from 6:00 to 18:00. The average temperature and humidity of the observation was recorded for each day of observation, usually around 25°C and 95% humidity within the tank.

### Continuous recording of parental care

Parental care was tracked in eight breeding pairs of *R. imitator* using modified home security cameras (*98*). Briefly, Wyze v3 home security cameras were suspended above the tadpole canisters facing directly down and supplied with 128-256 Gb SD cards that were refreshed every two weeks. Across 26 family recordings we scored 5,783 nest visits totaling 71,839 minutes, separating visits into those by the male parent alone (father), the female parent alone (mother), and coordinated visits in which both parents were at the nest simultaneously (coordinating). We documented the date and times each parent entered and left the nest along with any remarkable notes, such as egg feeding. Specifically, we measured each parental visit individually: coordinated visits occurred only when both individuals were in the same pool (e.g. if a coordinated pair visited, but eventually the male leaves, the times of a pair coordinating and a male visiting offspring alone would be separately quantified).

Pairs produced multiple tadpoles over the course of the study, and each tadpole was tracked across its individual developmental period as a separate observation from the day of tadpole transport, a period where (usually) fathers transport tadpoles from terrestrial egg clutches to bromeliad water pools (*27*, *48*, *49*). Family pairs were monitored continuously in their home tanks during a single tadpole-rearing window (median 30 days, range 15–35 days). Each tadpole was tracked across its individual developmental period, and parents were allowed to rear only one tadpole at a time. A total of 26 tadpole observations were collected across the eight pairs (range 2–5 tadpoles per pair). If parents were found transporting additional tadpoles, we provided them with empty canisters to deposit tadpoles that were then subsequently removed the same day of deposit. This was to prevent parents from allocating resources between siblings, which was beyond the scope of our current study. Each video recording, identified by a unique observation identifier, captured nest visits by the male, the female, and joint visits by both parents (coordination). Parents can be identified visually due to each individual frog having unique markings and coloration. Males were confirmed based on their ability to call. Visits were manually scored by trained observers (multiple labelers; labeler identity recorded per recording) as paired In and Out events with second-resolution timestamps, yielding 5,783 visit events totalling 71,839 minutes across 26 reference recordings.

For each trial, the recording length used for normalization was the number of complete observation days, excluding any explicitly marked gap days. The duration of every visit was computed as the elapsed time between paired In and Out timestamps, along with any caregiving annotations (trophic egg delivery, tadpole transport). Visit duration (“TimeDifference”) was calculated as ‘out’ (out of tadpole canister) − ‘in’ (into tadpole canister). Egg counts were verified in person. Within each recording, every potentially missing day was reviewed against the video record and reclassified as either: 1. a zero-visit day (recording active, no parental visits); 2. a missing day (camera off or data lost); or 3. a truncated day (partial-day recording). NumberofFullDays (NFD) was defined as the calendar-day span of the recording window minus camera-off days, with truncated days counted as full days.

### High and Low Investment Rule generation (PC1 Index)

To apply the same standard across downstream experiments, we built a rule using the reference per-variable means, standard deviations, PC1 loadings, and threshold, so that any new pair could be projected onto this axis and classified against the original 26-family reference cohort rather than re-clustered within each experimental dataset, which would not allow for meaningful cross comparisons. For each trial, the recording length used for normalization was the number of complete observation days, excluding any explicitly marked gap days. The duration of every visit was computed as the elapsed time between paired ‘in’ and ‘out’ timestamps.

Male-alone or Female-alone visits with durations exceeding 360 minutes (6 hours) were treated as unreliable indicators of parental care. Our rationale was that these extended stays almost exclusively occurred at the vivarium transition from light to dark, and, since *R. imitator* are diurnal, may instead reflect reduced movement due to darkness/sleeping. Family (coordinated) visits were retained regardless of duration. This filter removed 29 of 5,783 visits (∼0.50%), and is preserved in all downstream analyses for consistency. For each trial, we computed six metrics: the number of visits and the total minutes contributed by each of Male, Female, and Family, divided by the number of full observation days, yielding *Visits_X_perDay* and *Minutes_X_perDay* for X ∈ {male, female, family}. ‘Family’ metrics captured biparental coordination, whereas the ‘male’ and ‘female’ metrics captured individual investments by each parent.

We summarized parental coordination using a single principal component (PC1) computed from the two family metrics. We standardized to z-scores using the cohort mean and population standard deviation (ddof = 0). PCA was applied to the resulting 26 × 2 matrix; PC1 explained 62.3 % of variance, with loadings of +0.707 on each variable (the analytic optimum for two equally-weighted z-scored inputs, equivalent to averaging the two z-scores). The sign of PC1 was oriented so that positive scores corresponded to greater parental coordination. We refer to this scalar score as CarePC1 from hereon in the methods.

For interpretability of CarePC1, we chose to binarize the data into ‘high’ versus ‘low’ care, as our null hypothesis was that a simple coordination threshold was required for optimal offspring care. Two-class k-means clustering (k = 2, *n_init* = 20, *random_state* = 42) was applied to the distribution of CarePC1 scores to most agnostically establish this cutoff, as k-means is unsupervised in its clustering strategy (*99*). The cluster with the higher mean was labeled High and the other Low; the decision boundary was set at the midpoint between cluster centers (CarePC1 threshold = +0.186). This binarization yielded 11 High and 15 Low recordings out of 26. The frozen rule (variable means, standard deviations, PC1 loadings, and threshold) is recorded in the *PC1_rule* sheet of every output file derived from this rule and is reapplied unchanged to all downstream datasets, so that High/Low boundaries are a fixed external standard rather than a per-experiment cluster solution.

We compared the family-only PC1 to three alternatives: (i) a PC1 over all six per-day metrics (Visits and Minutes for Male, Female, and Family); (ii) a PC1 over four metrics (Family + Male only); and (iii) a simple cutoff requiring Minutes_Family_perDay ≥ 15. The family-only PC1 was retained because it produced the cleanest biological interpretation — high loading on coordinated nest attendance — and the strongest correlation with offspring body length (Spearman ρ = +0.67, p = 5 × 10⁻⁴, n = 23, versus ρ = +0.62 for the 6-variable rule on the same recordings). The simple 15-minute cutoff agreed with the family-only PC1 binary classification on 23 of 26 recordings.

The frozen CarePC1 rule was applied to three downstream experimental contexts in this paper: (i) TadBot exposure recordings, comparing the last 3 days of baseline to the first 3 days of TadBot exposure for each tank; (ii) the opioid pharmacology paired Saline-vs-Naltrexone recordings (one 7-day Saline week and one 7-day Naltrexone week per tank); and (iii) the RNAscope *coord/ctrl* recordings used for tissue collection. In each case, family visit count and total family minutes within the relevant window were divided by the local recording length to produce per-day rates, transformed to z-scores using the reference cohort’s means and standard deviations, projected onto the PC1 axis using the fixed loadings, and classified High or Low using the threshold of +0.186. This procedure ensures that High and Low refer to the same external standard across all experiments.

All preprocessing, PCA, and k-means clustering occurred in Python 3.8.1 with the following package versions: pandas, scikit-learn, and NumPy. The reproducible build script for CarePC1 is build_CarePC1_familyrule.py.

### Accelerometer Recordings

Tadpoles between stages 27-39 were retrieved and acclimatized to the behavioral arena for Reproductive females actively raising tadpoles were retrieved Tadpole and TadBot particle motion amplitudes (mV_pk-pk_) during begging bouts were determined by suspending a neutrally buoyant waterproofed triaxial accelerometer [Model VW3567A12; Sensitivity at 100 Hz: 10.42 mV/ms2 (x-axis), 10.03 mV/ms2 (y-axis), 10.37 mV/ms2 (z-axis); PCB Piezotronics, Depew, NY] that connected to a signal conditioner (gain = 100/axis; Model: 482A16; PCB Piezotronics, Depew, NY) inside the experimental canister just below the water’s surface. Particle motion amplitude (mV_pk-pk_) measurements were acquired using a National Instruments data acquisition system (Model: NI USB-6009, National Instruments, Austin, TX) and visualized using MATLAB software (MathWorks Inc., Natick, MA). Following particle motion measurements, power spectrum analysis was conducted to determine the frequency of tadpole and TadBot begging bouts.

### Robots

Robotic tadpoles (TadBots) were iterated originally from (*52*) and correctively tuned to the biological frequency using the accelerometer recordings. We used *R. imitator* tadpoles in Gosner stages 30-35 (*100*) for the physical size necessary to accommodate inner workings. TadBots are composed of a Rigid 4K (Formlabs Inc., Boston, MA) skeleton encased in Ecoflex 00-30 Platinum Cure Silicone (Smooth-On Inc., Macungie, PA) and have a total length of ∼20.5mm and width of ∼7.5mm at the widest point. Due to size constraints, including an actuator inside the bot itself was impractical. Instead, a Bowden cable mechanism was used to transmit pulling force from an externally mounted 6V brushed DC motor with a 10:1 gear ratio (Part number: 3061; Pololu Inc., Las Vegas, NV) on a linear guide rail (Part number: 6725K33; McMaster-Carr Supply Company, Elmhurst, IL). A Particle Argon microcontroller (Particle Industries, Inc., San Francisco, CA) was used to control TadBot motion remotely. Motor frequencies were controlled by applying pulse-width modulation (PWM) signals with duty cycles of ∼35% and ∼20%, resulting in frequencies of ∼8 Hz and ∼15 Hz to match tadpole swimming and begging behavior. A gaussian filter with σ = 0. 08 was applied to each signal to more realistically mimic natural motion, and the higher begging frequency was applied between periods of slower swimming behavior to avoid sudden movements that could scare parents. All external components were mounted to a laser-cut acrylic housing and clamped firmly to shelves for the duration of each test. Foam pads were placed between this housing and the shelf to dampen vibrations from the motor.

### PhosphoTRAP

We used phosphoTRAP to molecularly profile active neurons in three brain regions known to be responsive to offspring signal in poison frogs during begging, which uses an antibody for neural activation marker pS6 (Cat #44-923G, Thermofisher) to purify transcripts being translated by phosphorylated ribosomes at the time of collection. We exposed reproductive pairs to a begging or neutral living tadpole stimulus for 30 minutes. After which, parents were put into the dark for another 30 minutes.

RNAseq is then performed on the total input (input) RNA sample and the immunoprecipitated (IP) sample. RNA samples were processed and purified as previously described (*27*, *101*). RNA samples were purified using a SMART-Seq v4 Ultra Low Input RNA Kit for Sequencing (Takara, Mountain View, CA, USA), followed by library preparation using the Nextera XT DNA Library Prep kit (Illumina, San Diego, CA, USA), both according to manufactures’ protocols. Pooled equimolar library samples were run on an Illumina Hi-Seq 2500. Sequencing results were aligned to a *R. imitator* transcriptome built from *Ranitomeya imitator* Iso-Seq RNA data that was processed with Pilon (*102*). The filtered transcriptome was then annotated using Trinotate (*103*). After this, the unfiltered transcriptome was also annotated and mined for any short sequence neuropeptides that may have been lost in the Pilon process. These were manually added back to the transcriptome.

Count data was analyzed in using edgeR (*104*) to pair input and IPs as they are technically linked (a sample IP is an immunoprecipitate of its input). Differentially expressed genes were defined as having a p-value under 0.05 and a fold change greater than 0.6 in either direction. Separate matrices were generated by brain region (POA, pallium, and subpallium). A list of differentially expressed genes was generated for parents that received exposure to begging and non-begging tadpoles. Permutation tests for synchrony were only performed on the input RNA, not the IP RNA.

### Pharmacology

The experimenter was unaware of drug treatment identities until all analyses were completed. Each set of corresponding male frogs and tadpoles were collected from their tanks. Each frog was then weighed and measured before being sedated with administration of topical 20% benzocaine on the abdomen. Frogs were injected with 1 µL of naltrexone (naltrexone hydrochloride, 1 µg/g in 0.9% saline) or saline using a 2.5 µL 600-series Hamilton injector (Hamilton, Reno, NV, USA, 7632-01) and a custom 30 gauge, 25.4 mm length, 30° beveled needle. Following injection, frogs were allowed to recover for 30 minutes under experimenter observation, usually regaining consciousness in the first 10 minutes. Between injections, needles were sterilized using 70% ethanol and rinsed with two saline washes. Needles were then sanitized in an acetone bath.

For each trial, tadpoles were moved from their terraria canisters into a clear, acrylic arena (5 x 5 x 5 cm) with 50 mL of reverse osmosis conditioned (Josh’s Frogs Dechlorinator Tap Water Conditioner, Owosso, MI, USA) DI water using a cut plastic transfer pipette. Each arena was placed on a light pad (10 x 10 x 15 cm) with mirrors placed on adjacent sides angled at 60° to allow simultaneous filming of the top and side views. Each tadpole was filmed using GoPro cameras (GoPro HERO7 Black, 1080p, 240 fps; GoPro, San Mateo, CA, USA) placed directly above the arena. Each trial was conducted between 8:00 and 11:00 AM. The tadpole acclimated for 5 minutes, after which their male parent frog was added into the enclosure for 20 minutes. After the trial, the tadpole was returned to their canister and the canister and frog were returned to their tank. The videos collected from these trials were later analyzed using the software BORIS. The behaviors analyzed were the number of times and duration of the tadpole swimming, begging, and being in proximity of the frog, with proximity defined as being within one length of the tadpole’s body.

While returning the tadpole and frog to their tank, a wyze camera was attached to the wall of the tank positioned directly above the tadpole canister with velcro, ensuring that there was sufficient storage for seven days of video recording. After the seven days, this video was analyzed to determine how many times the parent frogs visited the tadpole, and for how long.

This procedure was repeated seven days later with the same frog/tadpole combination, but injecting the frog with whichever solution had not yet been used.

### Behavior and tissue collections for parent-parent coordination for RNAscope

Families were recorded from the day of tadpole deposition as described above. We waited until at least 10 days passed before collecting mothers and fathers. For the coordination category, we waited at least 30 minutes of coordination before collecting the frogs. We anesthetized frogs with topical administration of 20% benzocaine on the abdomen and then decapitated. After euthanasia, we quickly dissected the brain and embedded the brain in OCT (Tissue-Tek, Sakura Finetek USA, Torrance, CA, USA) in a 1.5 mL Eppendorf tube with the conical tip removed. The brain was then snap frozen in dry ice until the block was solid. The tissue block remained under –80℃ until use. On the day of sectioning, tissue blocks were sectioned at 15 microns at 18℃ with slides dried at room temperature until sectioning was complete, after which the slides were stored at –80℃ until use. The full stepwise protocol and details of all reagents are available at Protocols.io: https://www.protocols.io/view/rnascope-multiplex-fluorescent-v2-labeling-of-frog-261ge874dg47/v8. Briefly, these steps are described below. On the first day of the assay, slides were removed from the –80℃ and post-fixed in 4% PFA/1× PBS for 60 min at room temperature, rinsed in 1×PBS, dehydrated through a graded ethanol series (50%, 70%, and 100%, the last repeated three times; 5 min each), air-dried, and bordered with a hydrophobic barrier pen. Sections were then treated with RNAscope hydrogen peroxide (15 min, room temperature) and Protease IV (30 min, room temperature), with DI-water rinses between steps. Target probes against proenkephalin (*PENK*), galanin (*Gal*), and fos—assigned to channels C1–C3—were combined at a 50:1:1 (C1:C2:C3) ratio, applied at ∼150 µL per slide, and hybridized for 2 h at 40 °C in a HybEZ oven, after which slides were washed in 1× wash buffer (with an optional overnight hold in 5× SSC at room temperature).

On the second day, signal was amplified with AMP1 (30 min), AMP2 (30 min), and AMP3 (15 min) at 40 °C, and each channel was developed sequentially—HRP-Cx (15 min), followed by the assigned TSA Vivid fluorophore (30 min), then HRP blocker (15 min)—for C1, C2, and C3 in turn. Fluorophores 520, 570, and 650 were used at approximately 1:1500 (520 and 570) and 1:5000 (650) in the TSA buffer, with 1× wash buffer washes between all steps for 2 minutes. Finally, sections were counterstained with DAPI (30 s, room temperature) with excess removed, then mounted in ProLong Gold Antifade, coverslipped, dried overnight in the dark, sealed, and stored at 2–8 °C.

### Marker Gene Enrichment Analysis

We used the top 500 marker genes as determined for 117 subclasses found in *Ranitomeya imitator*. We then restricted it to only genes that were markers for at least one cell type. We categorized genes as enriched in the phosphoTRAP in the begging condition if the begging phosphoTRAP IP/input LFC minus the non-begging LFC was greater than a chosen cutoff (2, 3, or 4) and vice versa for enrichment in non-begging. We then used a one-sided binomial test to assign a p-value to each cell type. We took the average rank, sorted by p-value, across three different cutoffs (difference in log fold-change of 2, 3, and 4) to ensure that results were robust to different parameter choices. This mean rank is plotted in **Fig 5**.

## Acknowledgements

We are grateful to members of the O’Connell and Luo laboratories for providing feedback and comments throughout the project. We thank Alexander L. Starr for critical reading of the manuscript and feedback on analyses.

## Author contributions

Contributions were defined according to CRediT guidelines. Conceptualization: B.C.G., L.A.O., Methodology: B.C.G., E.R., T.G.C., L.S.R., Y.W., P.K., M.T.F.; Software: B.C.G., T.G.C., L.S.R,. Y.W., P.K.; Validation: B.C.G., A.Z.R.; Formal analysis: B.C.G., L.S.R., Y.W., P.K.; Investigation: B.C.G., A.Z.R., E.R., A.A.C., M.J.D, P.R.B., L.G.A., Resources: M.P.L., K.S.M., M.C., L.A.O.; Data curation: B.C.G., Writing-Original Draft: B.C.G., L.A.O.; Writing-Review & Editing: B.C.G., L.A.O., A.A.C., Y.W, L.S.R., L.G.A.; Visualization: B.C.G., P.K., E.R.; Supervision: B.C.G., T.G.C., L.A.O. Project administration: B.C.G., T.G.C., M.C., L.A.O.; Funding acquisition: L.A.O.

## Data and materials availability

PhosphoTRAP data can be accessed at NIH SRA (PRJNA1261603). Reproducible data analyses can be accessed on GitHub (https://github.com/laurenoconnelllab/opioid-paper).

## Supplementary Materials

**Supplementary Figure 1.**
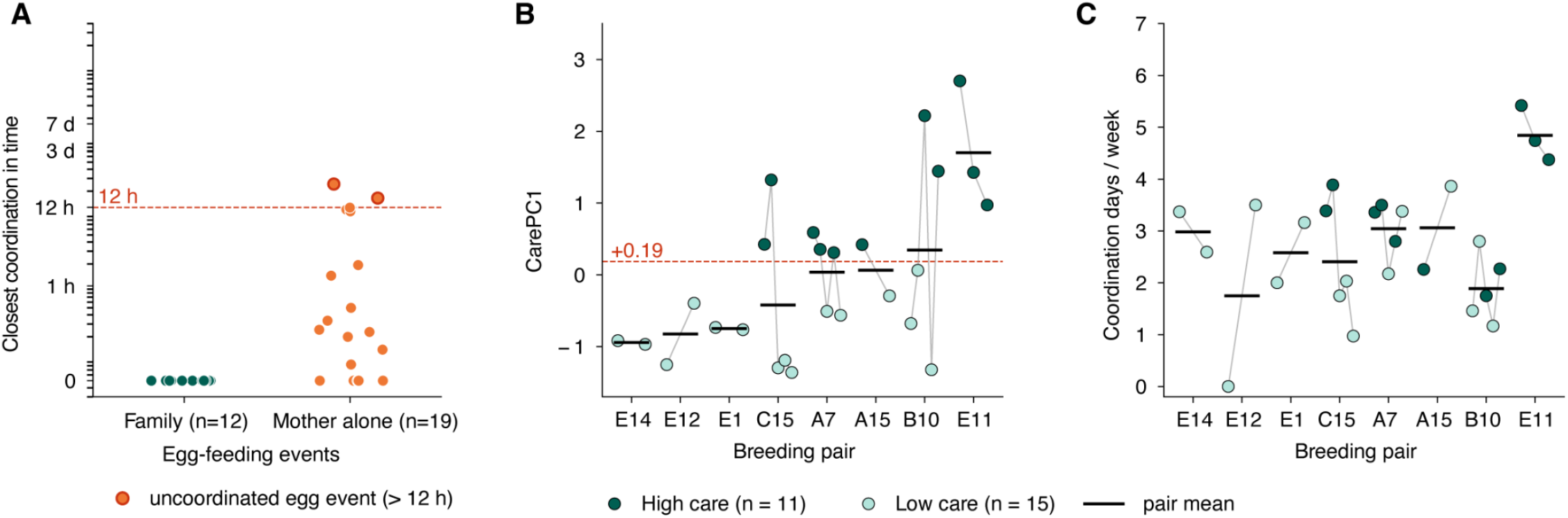
Coordination varies within and between *R. imitator* pairs. **(A)** Egg-provisioning events logged during coordinated (Family, n = 12) or solo-mother (Mother alone, n = 19) nest visits across 11 recordings, plotted against the time to the nearest coordinated visit in that recording (log scale; events occurring during or abutting a coordinated visit are shown at 0). Of the 19 solo-mother egg events, 17 had a coordinated visit within 12 h (dashed line; median gap 14 min) and 2 did not (red). Relative to all 822 solo maternal visits in these recordings, 2 (0.24%) involved egg provisioning with no coordinated visit within 12 h. **(B)** CarePC1 for each of the 26 recordings grouped by breeding pair (8 pairs, 2–5 recordings each, ordered by pair mean), with recordings in chronological order from left to right (grey connectors) and black bars marking the pair mean. Points are colored by care classification (dark teal, High; light teal, Low; dashed red line, k-means cutoff at CarePC1 = +0.19). Four of 8 pairs were classified both High and Low across their own recordings, and 7/26 recordings fall on the opposite side of the cutoff from their pair’s majority call. Of the variance in CarePC1, 44.5% lies between pairs and 55.5% within pairs (ICC = 0.25; one-way ANOVA = 2.06, *p* = 0.10). **(C)** Days per week with at least one coordinated visit, per recording, with the same pair layout and colors as **(B)**. High-care recordings coordinated on more days per week than Low-care recordings (median 3.39 vs 2.17 days/week; n = 11 vs 15; Wilcoxon rank-sum W = 128, *p* = 0.021); 53% of the variance lies between pairs. Pair means for this panel are the large points in **Fig 1C**.

**Supplementary Figure 2.**
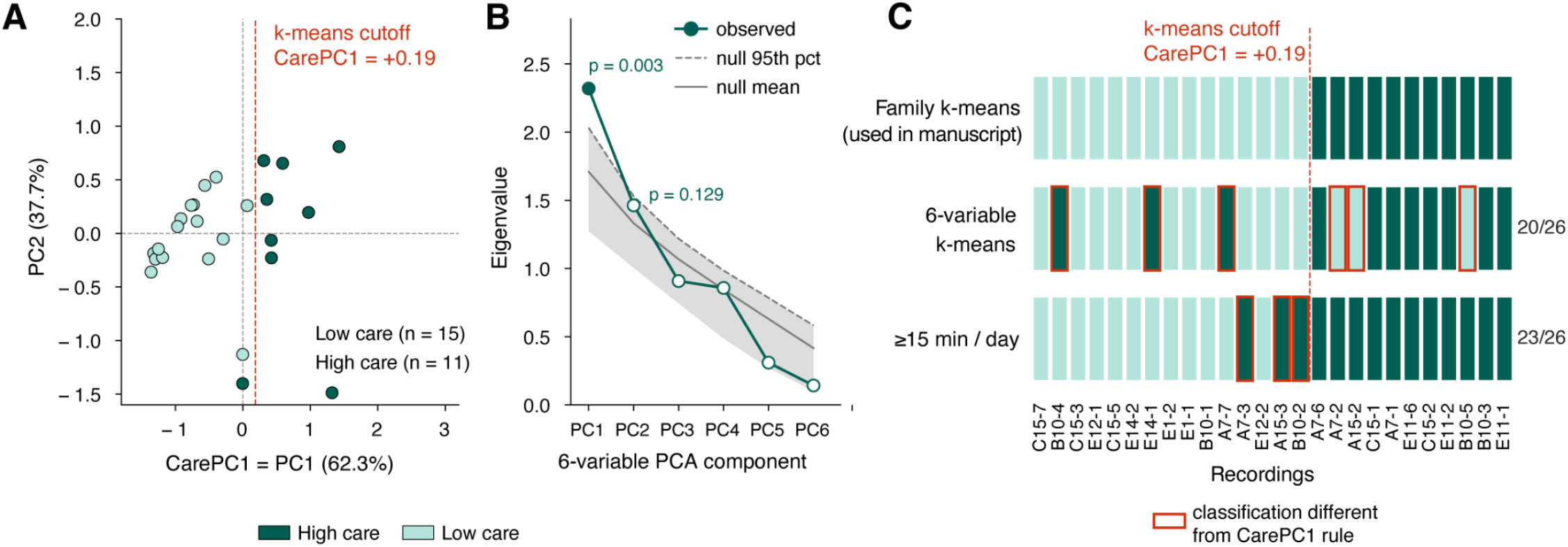
Robustness of the High- and Low-care classification. **(A)** Family-only principal component analysis used for the classification (n = 26 recordings). Coordinated visits per day and coordinated minutes per day were z-scored and projected onto their principal components; PC1 (CarePC1; loadings 0.71 and 0.71, 62.3% of variance) and PC2 (37.7%). Points are colored by the High (n = 11) or Low (n = 15) call from k-means clustering (k = 2) on CarePC1 (dashed red line, cutoff = +0.19). (B) Horn’s parallel analysis of the six-variable PCA shown in **Fig 2E**. Observed eigenvalues (teal) are compared with a null distribution from 5,000 permutations of each variable across recordings (grey band, 95th percentile; solid line, null mean). PC1 (eigenvalue 2.32, 38.7% of variance) exceeds the null 95th percentile (permutation p = 0.003); PC2 (1.46, 24.4%) does not (p = 0.13). **(C)** High/Low call for every recording (columns, ranked by CarePC1) under three rules: the family-only k-means rule used in the manuscript (top); k-means on PC1 of the six-variable PCA (father, mother and coordinated visits and minutes per day; cutoff +0.18); and a simple threshold of ≥ 15 min/day of coordinated nest attendance. Red outlines mark calls that differ from the family-only rule. The six-variable rule agrees on 20/26 recordings (Cohen’s κ = 0.53) and the threshold rule on 23/26 (κ = 0.77); 17/26 recordings receive the same call under all three rules. Threshold disagreements are all Low-care recordings within 0.7 units of the cutoff, whereas six-variable disagreements include recordings far from the cutoff (up to 1.5 units), reflecting the weight that rule gives to solo-parent attendance.

**Supplementary Figure 3.**
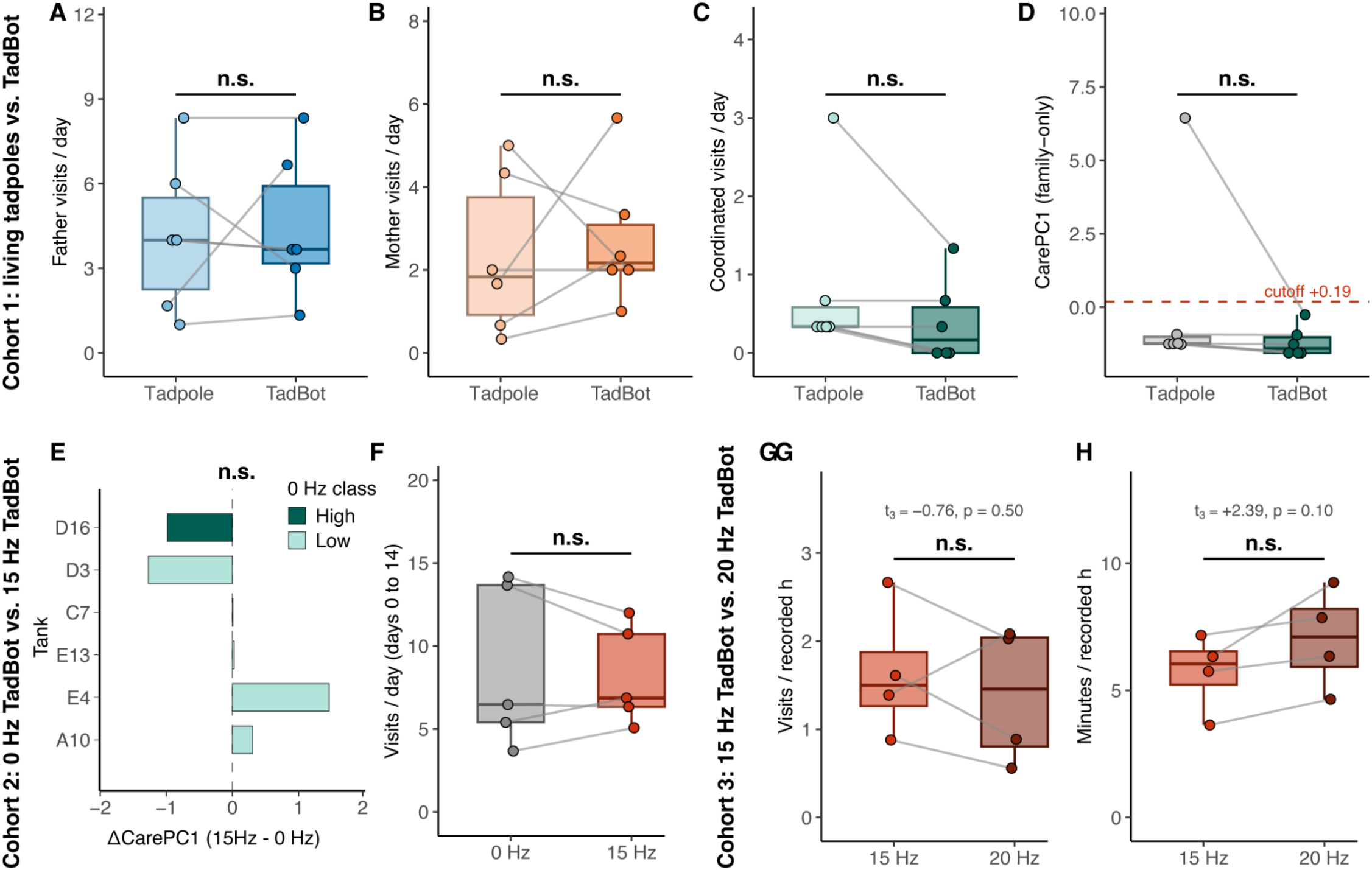
Extended TadBot experiments. (A–D) Cohort 1 (n = 6 pairs): parental nest visits during the last 3 days with a live tadpole and the first 3 days after it was replaced by a TadBot vibrating at the begging frequency. Points are pairs, grey lines connect the same pair, boxes show median and IQR. Neither father (**A**; paired t₅ = 0.26, p = 0.80), mother (**B**; t₅ = 0.40, p = 0.71) nor coordinated (**C**; t₅ = −1.75, p = 0.14) visits per day changed significantly. **(D)** Family-only CarePC1, computed with the classification rule from the main text (dashed red line, cutoff +0.19), decreased in 6 of 6 pairs but not significantly (t₅ = −1.17, p = 0.29); the single High-care pair at baseline fell below the cutoff. **(E)** Cohort 2 (n = 6 pairs): change in family-only CarePC1 over the first three trial days between a TadBot vibrating at the begging frequency (15 Hz) and a non-vibrating TadBot (0 Hz), per pair, colored by the pair’s care class at 0 Hz. Mean Δ = −0.08 (t₅ = −0.19, p = 0.86). In the same window total visits per day were higher at 15 Hz (Fig 3D), but father (t₅ = 1.08, p = 0.33), mother (t₅ = 0.86, p = 0.43) and coordinated (t₅ = 0.00, p = 1.0) visits did not differ individually. **(F)** The 15 Hz effect on visitation was transient: across the full 15-day window (days 0–14), visits per day did not differ between 0 Hz and 15 Hz (t₄ = −0.53, p = 0.63, n = 5; one pair excluded because its 15 Hz recording ended on day 7). **(G–H)** Cohort 3 (n = 4 pairs): pairs presented simultaneously with TadBots vibrating at 15 Hz and 20 Hz showed no difference in visits per recorded hour (G; t₃ = −0.76, p = 0.50) and a non-significant trend toward more time at the 20 Hz TadBot (H; t₃ = 2.39, p = 0.10). n.s., not significant (p > 0.05); all tests are paired t-tests.

**Supplementary Figure 4.**
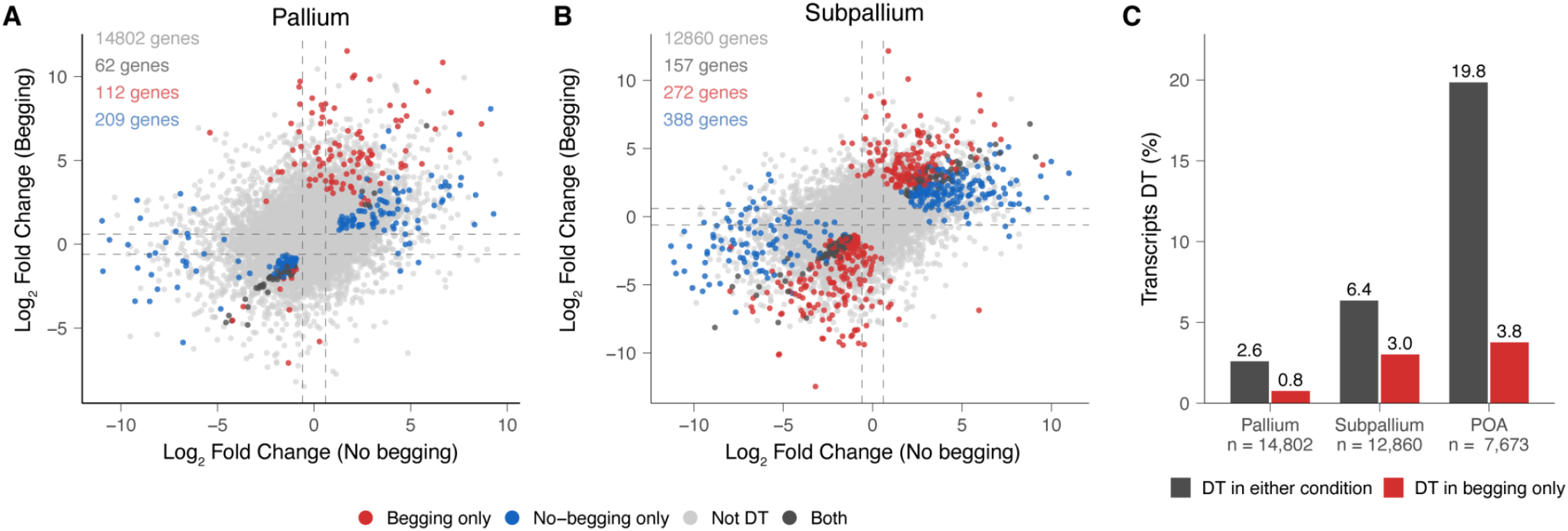
phosphoTRAP differential translation outside the preoptic area. (A–B) Translating-ribosome (IP) versus input RNA-seq for tissue punches including the pallium **(A)** and subpallium **(B)**, in parents exposed to begging or non-begging tadpoles (sexes pooled; edgeR likelihood-ratio test per region and condition). Each point is one transcript tested in both conditions; axes show log₂ fold change (IP vs input) under the no-begging (x) and begging (y) conditions, as in Fig 4B. Transcripts are classed as differentially translated (DT; p_adj < 0.05 and |log₂FC| > 0.6, dashed lines) in begging only (red), no-begging only (blue), both (dark grey) or neither (light grey); counts are given in each panel (pallium: 112, 209, 62 of 14,802; subpallium: 388, 272, 157 of 12,860). **(C)** Percentage of tested transcripts DT in either condition (dark grey) and in the begging condition only (red) for the pallium, subpallium and POA (n = transcripts tested in both conditions). Begging-specific recruitment of translation is concentrated in the POA (3.8% vs 0.8% and 3.0%).

**Supplementary Figure 5.**
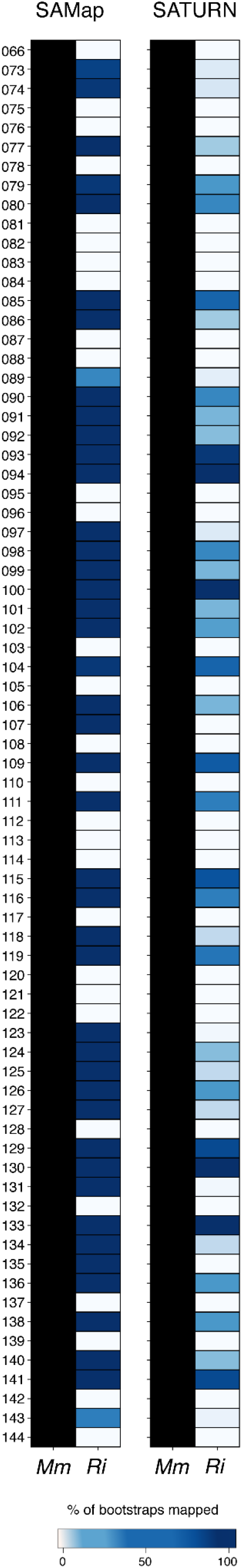
Mapping mouse hypothalamic subclasses to *Ranitomeya imitator*. Mapping of homologous cell types at subclass level. Each row represents one of the 73 hypothalamus subclasses in the mouse (*70*), with the subclass IDs on the left (full names provided in **table S2**). From left to right, heatmaps represent the fraction of resampling runs that mapped to the corresponding mouse subclass across 30 iterations of SAMap or SATURN. Color saturation indicates SAMap/SATURN score (% of bootstraps mapped, indicating homology).

**Supplementary Video 1. Care behavior in *Ranitomeya imitator.*** A coordinated nest visit: the father calls, both parents enter the nest, the tadpole begs, and the mother will (sometimes) provision a trophic egg.

